# A nanobody-based system to induce proximity between host proteins and the parasitophorous vacuole membrane during *Plasmodium berghei* liver-stage development

**DOI:** 10.64898/2026.12.07.772115

**Authors:** Laura Torres, Zacharias Thiel, Ashley A. Lantigua, Carole Manneville, Matthew E. Fishbaugher, Melanie Lam, Jyothsna R. Kumar, Allison Torres, Maude Patoor, David Marcellin, Sebastian A. Mikolajczak, Beat Nyfeler, Anke Harupa, Gabriel Mitchell

## Abstract

Host-directed therapies that modulate cellular processes involved in intracellular infection may provide alternatives to current antimicrobial treatments. For instance, proximity-inducing therapeutics capable of recruiting host effectors to pathogens could trigger host cell-autonomous defenses, including antimicrobial autophagy and lysosomal degradation. Here, we developed a nanobody (VHH)-based system to induce proximity between the parasitophorous vacuole membrane (PVM) and host proteins during the liver phase of the rodent malaria parasite *Plasmodium berghei*. Transgenic parasites expressing GFP fused to the host cytosol-exposed C-terminal domain of the PVM protein UIS4 (UIS4-GFP) were generated and characterized using liver-stage infection assays and a mouse infection model. UIS4-GFP parasites developed into liver-stage schizonts and completed the malaria life cycle, although with delayed kinetics compared with wild-type *P. berghei*. Host cells expressing an N-terminal mCherry fusion with an anti-GFP VHH (VHH_GFP_) demonstrated efficient recruitment of the VHH to the PVM of UIS4-GFP parasites. Cells expressing VHH_GFP_ fused to the autophagy cargo receptor p62 (VHH_GFP_-p62) promoted autophagic targeting and degradation of GFP-tagged mitochondria, validating the functionality of the VHH-based system. Although VHH_GFP_-p62 also increased recruitment of p62 to the PVM of UIS4-GFP parasites, liver-stage development was unaffected, suggesting that p62 recruitment alone is insufficient to impair liver-stage development. Overall, this study establishes a VHH-based platform to induce proximity between host proteins and liver-stage parasites. This platform provides a versatile tool to investigate host-parasite interactions and systematically evaluate host effectors for their ability to promote the clearance of *Plasmodium* liver stages and other intracellular pathogens.

**IMPORTANCE:** Proximity-inducing approaches bring biomolecules together to trigger specific biological processes and have emerged as powerful tools for therapeutic development and mechanistic studies, with targeted protein degradation representing a prominent example. Here, using the rodent malaria parasite *Plasmodium berghei*, we establish a nanobody-based system for induced recruitment of host proteins to the parasitophorous vacuole membrane of intracellular liver-stage parasites. This work extends the concept of induced proximity to the host-pathogen interface and provides a platform to test diverse host effectors for their ability to alter parasite development and, ultimately, promote clearance. More broadly, this strategy could be applicable to other intracellular pathogens and, by leveraging active host processes against metabolically quiescent microbes, may be particularly valuable against dormant forms, including *Plasmodium* hypnozoites.

## INTRODUCTION

Proximity-inducing approaches can be used to bring together distinct biomolecules and trigger specific biological processes (1, 2), with potential applications for the development of therapeutics and as a tool to dissect biological mechanisms. Proximity-inducing therapeutics have most notably demonstrated their potential in the context of targeted protein degradation (TPD), in which an E3 ubiquitin ligase is forced to ubiquitylate a protein target (e.g., through the action of a heterobifunctional small-molecule binder), thereby promoting its degradation by the proteasome (3, 4). In principle, proximity-inducing approaches could be applied to manipulate virtually any biological process (1, 2), including autophagy and lysosomal degradation (5), and target not only proteins but also diverse macromolecules, entire organelles, and intracellular microbes. Selective autophagy can be initiated through the recruitment of autophagy cargo receptors (e.g., p62), which bind ATG8-family proteins on autophagosomal membranes, thereby promoting cargo sequestration and subsequent lysosomal degradation (6–8). Several proteins involved in autophagy are currently being explored as entry points (or effectors) for the development of autophagy-mediated targeted degradation strategies in the context of non-communicable diseases (5, 9). Given the well-established role of autophagy in host cell-autonomous defense, similar proximity-inducing approaches could be leveraged to target intracellular microbes.

Malaria is a life-threatening infectious disease caused by *Plasmodium* parasites that affect hundreds of millions of people annually (10). Shortly after the bite of an infected mosquito, salivary gland *Plasmodium* sporozoites reach the liver via the bloodstream, where they infect hepatocytes (11). Within hepatocytes, parasites reside inside a parasitophorous vacuole, which is delimitated from the host cell cytosol by the parasitophorous vacuole membrane (PVM). Decorated by several parasite-encoded PVM proteins, this membrane constitutes the primary host-parasite interaction interface. By leveraging both hepatocyte and parasite pathways, intravacuolar parasites undergo differentiation and a rapid replication process, mature into liver-stage schizonts, and ultimately release thousands of progeny into the bloodstream, initiating the cycle of red blood cell infection and the symptomatic phase of malaria. In addition to liver-stage schizonts, *Plasmodium* species causing relapsing malaria form hypnozoites, which remain quiescent for months or even an entire year before activating and causing clinical relapses (12). Hypnozoites are tolerant to most antimalarials, presumably because of their low metabolic activity, creating an unmet need for radical cure therapies active against them. By targeting active host processes of hepatocytes rather than the parasite itself (13, 14), host-directed proximity-inducing therapeutics could overcome the intrinsic tolerance of hypnozoites to conventional antimalarials and provide an alternative strategy for the treatment of *Plasmodium* infections.

This study builds on our previous efforts to develop host-directed targeted degradation strategies against liver-stage parasites, with the ultimate goal of targeting hypnozoites (see (15) for a related study). Given the technical challenges associated with studying *Plasmodium* species causing relapsing malaria (12, 16), we sought to establish a proof-of-concept for induced recruitment of host proteins to the liver-stage PVM using the genetically tractable rodent parasite *Plasmodium berghei*, which can be readily manipulated and used to infect immortalized cell lines. Inspired by our previous work prototyping autophagy-mediated targeted degradation of intracellular host targets (5), we developed a system based on the intracellular expression of anti-GFP nanobodies (VHH_GFP_) and the use of transgenic *P. berghei* parasites expressing GFP fused to the host cytosol-exposed domain of the PVM protein UIS4 (UIS4-GFP) (Fig. 1). This system enables the recruitment of effector proteins to *Plasmodium* liver stages and has the potential to provide insights into host-parasite interactions. Moreover, this system might serve as a platform to systematically assess host effectors for their ability to interfere with liver-stage parasite development.

**Figure 1.**
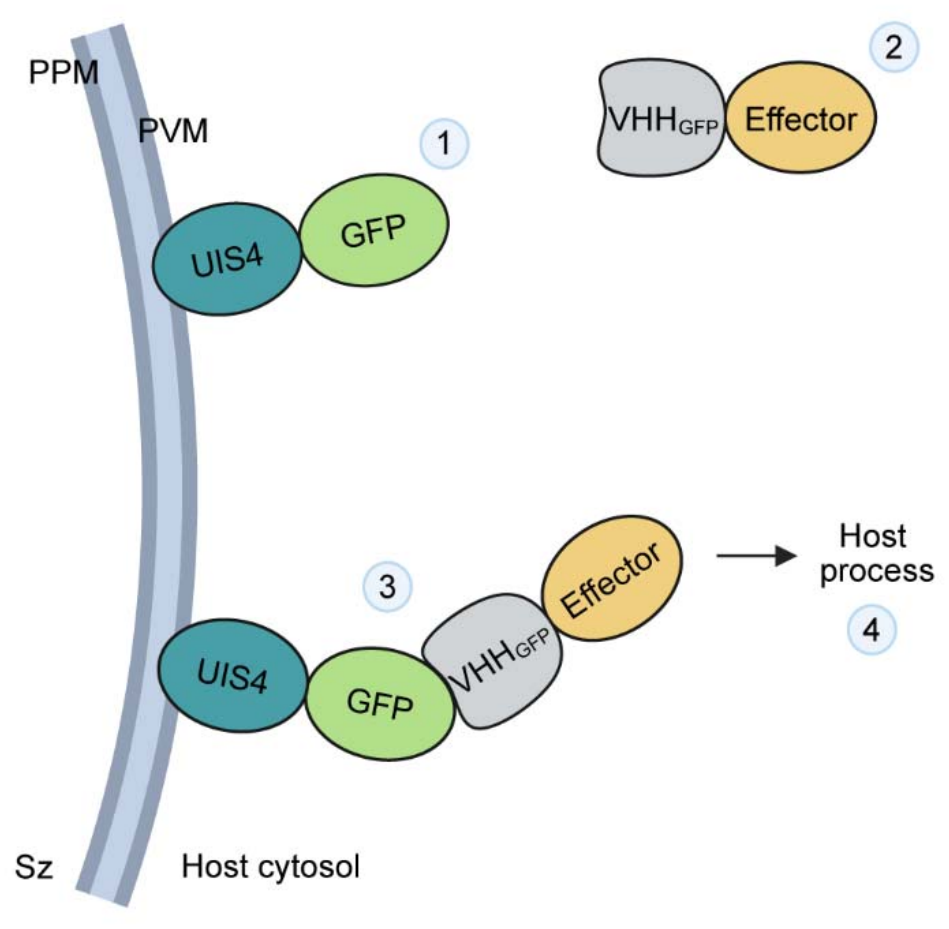
Induced proximity between a host protein and the *Plasmodium* liver stage PVM protein UIS4-GFP using a VHH_GFP_ intrabody. The illustration shows: (**1**) GFP fused to the host-cytosol exposed C-terminal domain of UIS4, (**2**) a VHH_GFP_-effector fusion protein expressed in the host cytosol, (**3**) binding of VHH_GFP_ to GFP, and (**4**) subsequent induction of an effector-mediated host process at the *Plasmodium* PVM. PPM, parasite plasma membrane; PVM, parasitophorous vacuole membrane; Sz, schizont.

## RESULTS

### Generation and characterization of *Plasmodium* parasites expressing UIS4-GFP

To generate a nanobody-based system enabling the induced recruitement of host proteins to the PVM of *P. berghei* liver stages, transgenic parasites were created by fusing GFP to the host cytosol-exposed domain of UIS4 (Fig. 2A and S1) using a strategy previously described (15). A liver-stage infection assay in the Huh7 human hepatoma cell line confirmed that the resulting parasites expressed UIS4-GFP at the PVM (Fig. 2B-C). Although transgenic parasites tended to form fewer liver stages than wild-type *P. berghei*, this difference did not reach statistical significance (Fig. 2D). Moreover, liver-stage size was comparable between transgenic and wild-type parasites (Fig. 2E). Consistent with these observations, mice inoculated with *P. berghei* UIS4-GFP salivary gland sporozoites completed the liver phase of infection, albeit with delayed kinetics compared with wild-type parasites (Fig. 2F). Together, these findings demonstrate that transgenic *P. berghei* parasites express UIS4-GFP at the PVM while retaining the ability to complete their life cycle.

**Figure 2.**
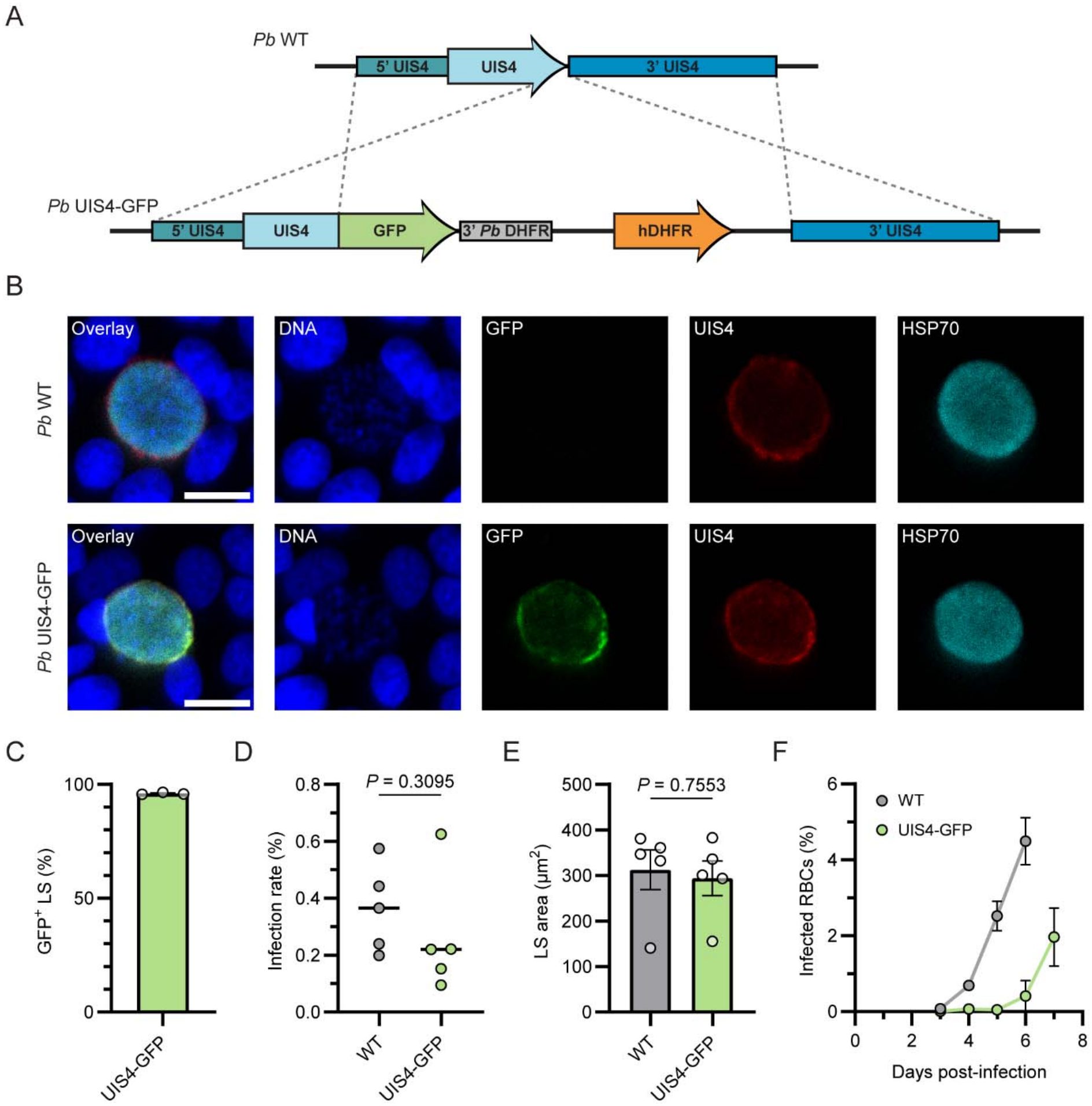
Generation and characterization of *P. berghei* (*Pb*) UIS4-GFP. **(A)** Schematic of the wild-type (WT) UIS4 and UIS4-GFP loci in *P. berghei*. Dotted grey lines indicate the homologous region used for allelic replacement. (**B**) Confocal micrographs of Huh7 cells infected for 2 days with *P. berghei* WT and UIS4-GFP and stained for DNA (blue), UIS4 (red), and *Pb* HSP70 (cyan). GFP fluorescence is also shown (green). Scale bars are 15 µm. (**C**) Proportion of GFP-positive liver stages for Huh7 cells infected with *P. berghei* UIS4-GFP. Median values were calculated from 4-12 technical replicates for each experiment. Results are expressed as the mean ± SEM from three independent experiments (N=3). **(D)** Infection rates (% liver stages (LS) relative to host nuclei) for *P. berghei* WT and UIS4-GFP. Median infection rates were calculated from 4-8 technical replicates for each experiment. Solid black lines indicate medians from five independent experiments (N=5). No statistically significant difference was detected (*P*=0.3095, Mann-Whitney test). **(E)** Areas of *P. berghei* WT and UIS4-GFP liver stages at 2 days post-infection. For each experiment, median liver-stage areas were determined for each well and averaged across four technical replicates. Results are expressed as the mean ± SEM from five independent experiments (N=5). No statistically significant difference was detected (*P*=0.7553, unpaired *t* test). (**F**) Blood stage parasitemia in mice infected with *P. berghei* sporozoites. Mean parasitemia was calculated from 2-3 mice per parasite line for each experiment, except for one *P. berghei* WT group at 6 days post-infection, which consisted of a single mouse. Results are expressed as the mean ± SEM from two independent experiments (N=2). Data from mice infected with *P. berghei* WT were also reported in a previous publication (15) as the corresponding *in vivo* experiments were performed in parallel.

### Recruitment of VHH_GFP_-mCherry to the PVM of *P. berghei* UIS4-GFP

To provide an initial proof-of-concept that the interaction of VHH_GFP_ (5, 17) and GFP can be leveraged to recruit host proteins to the PVM of *P. berghei* liver stages, Huh7 cells expressing either mCherry alone or VHH_GFP_-mCherry were generated. At 48h post-infection with *P. berghei* sporozoites, cells expressing VHH_GFP_-mCherry showed a specific enrichment of mCherry fluorescence at the PVM of UIS4-GFP parasites, whereas no significant enrichment was observed around wild-type parasites (Fig. 3A-B). Recruitment of VHH_GFP_-mCherry to liver stages did not significantly affect infection rates (Fig. 3C) or liver-stage development (Fig. 3D). Together, these results demonstrate that the VHH_GFP_-GFP interaction can be used to recruit host proteins to the PVM, thereby establishing a VHH-based proximity-inducing platform for *P. berghei* liver stages.

**Figure 3.**
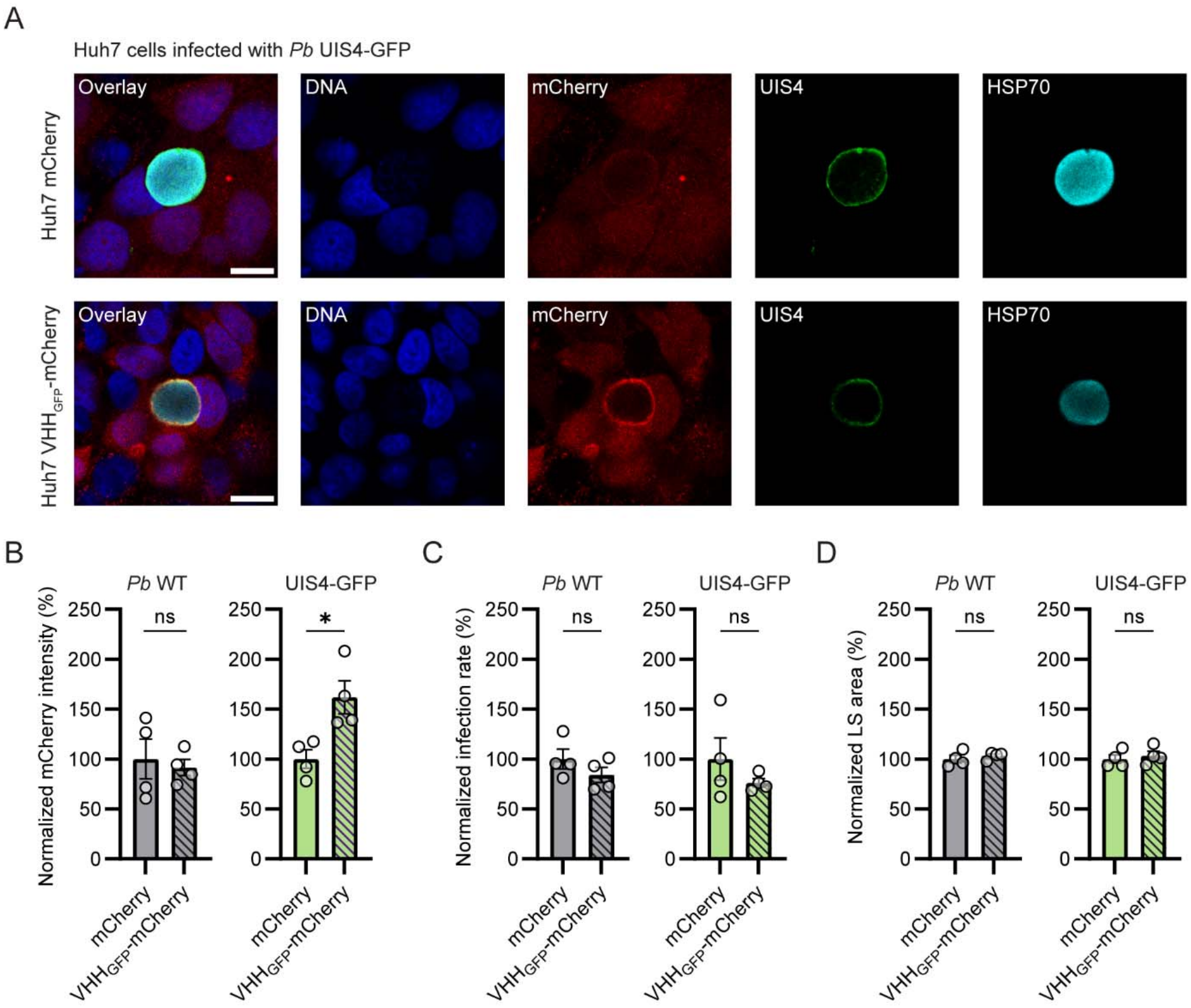
Recruitment of VHH_GFP_-mCherry to the PVM of *P. berghei* (*Pb*) UIS4-GFP. (**A**) Confocal micrographs of Huh7 cells expressing mCherry (top row) and VHH_GFP_-mCherry (bottom row) and infected with *P. berghei* UIS4-GFP for 2 days. Cells were stained for DNA (blue), UIS4 (green), and *Pb* HSP70 (cyan). mCherry fluorescence is also shown (red). Scale bars are 15 µm. (**B**) Normalized mCherry fluorescence intensity associated with *P. berghei* wild-type (WT) and *P. berghei* UIS4-GFP in Huh7 mCherry and Huh7 VHH_GFP_-mCherry cells. Median integrated fluorescence intensities were calculated for each well, averaged across technical triplicates, and normalized to the corresponding infected Huh7 WT control. (**C**) Normalized infection rates for *P. berghei* WT and UIS4-GFP in Huh7 mCherry and Huh7 VHH_GFP_-mCherry cells. Median infection rates were calculated from 2-3 technical replicates for each experiment and normalized to the corresponding infected Huh7 WT control. (**D**) Normalized liver stage (LS) area of *P. berghei* WT and UIS4-GFP in Huh7 mCherry and Huh7 VHH_GFP_-mCherry cells. Median areas were determined for each well, averaged across 2-3 technical replicates, and normalized to the corresponding infected Huh7 WT control. (**B-D**) Results are expressed as mean ± SEM percents of Huh7 mCherry cells infected with *P. berghei* WT or UIS4-GFP from four independent experiments (N=4). Unpaired *t* tests were used to evaluate differences between Huh7 mCherry and Huh7 VHH_GFP_-mCherry cells (*, *P*<0.05; ns, not significant).

### Generation and characterization of Huh7 cells with inducible expression of VHH_GFP_-p62

We next sought to utilize our nanobody-based system to recruit the autophagy cargo receptor p62, as previously described (5). To reduce background from endogenous p62 expression, Huh7 p62^−/−^ cells were engineered to express either VHH_GFP_ or VHH_GFP_-p62 under the control of a doxycycline (dox)-inducible promoter. Because this approach was previously established in HeLa cells, we first assessed whether VHH_GFP_-p62 retained its ability to promote autophagic targeting in Huh7 cells using the mitoQC system (5, 18), in which GFP and mCherry (mCh) are fused in tandem to the mitochondrial targeting sequence of the outer mitochondrial membrane (OMM) protein FIS1 (Fig. 4A). Because GFP, but not mCherry, is quenched within acidic compartments, mitoQC enables monitoring of mitochondrial delivery to lysosomes through the appearance of mCh^+^/GFP^−^ puncta. In addition, the GFP moiety provides a mitochondrial target that can be recognized by VHH_GFP_ (5). Consistent with previous observations in HeLa cells (5), induction of VHH_GFP_-p62 expression in Huh7 mitoQC cells resulted in a significant increase in mCh^+^/GFP^−^ puncta (Fig. 4B-C), indicative of enhanced autophagic sequestration of mitochondria. In contrast, expression of VHH_GFP_ alone increased overall GFP fluorescence (Fig. 4B), consistent with its reported GFP-enhancing properties (17), but did not induce formation of mCh^+^/GFP^−^ puncta (Fig. 4B-C). Formation of mCh^+^/GFP^−^ puncta was inhibited by the lysosomal V-ATPase inhibitor bafilomycin A1 and the VPS34 inhibitor PIK-III (19) (Fig. S2), confirming that this process depends on autophagy, as previously reported (5). Importantly, expression of VHH_GFP_-p62 resulted in reduced abundance of multiple mitochondrial proteins (Fig. 4D, S3, and S4), demonstrating that autophagic sequestration led to degradation of mitochondrial components. Together, these results validate the ability of VHH_GFP_-p62 to direct GFP-tagged cargo into the autophagic pathway in Huh7 cells.

**Figure 4.**
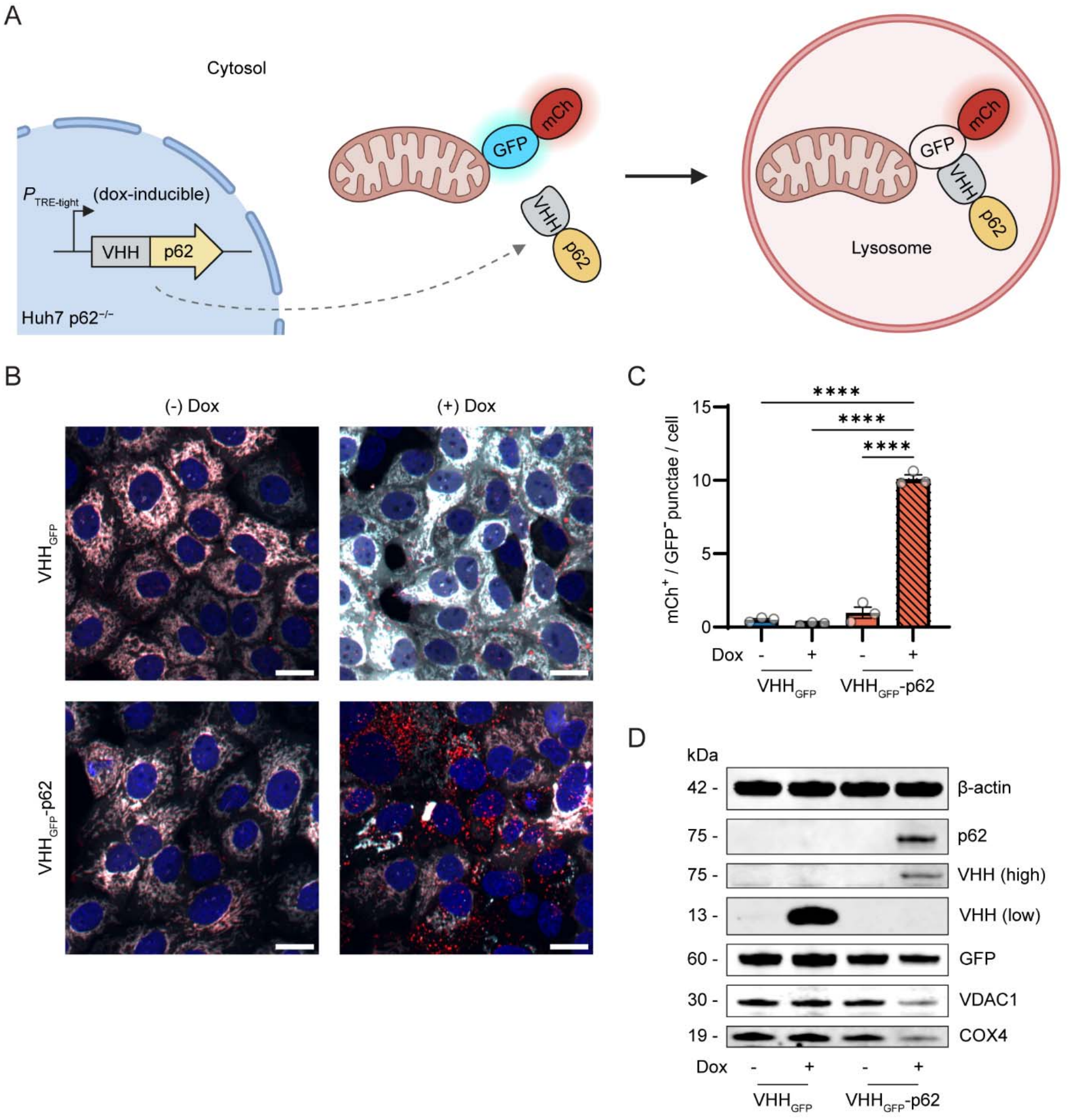
Validation of VHH_GFP_-p62 in Huh7 cells using the mitoQC system. (**A**) Schematic of the mitoQC assay used to assess VHH_GFP_-p62 activity in Huh7 p62^−/−^ cells. VHH_GFP_-p62 is expressed under the control of a doxycycline (dox)-inducible promoter and mitochondria are tagged with GFP and mCherry (mCh). Autophagic sequestration of mitochondria within acidic lysosomal compartments quenches GFP, but not mCherry, resulting in the appearance of mCh^+^/GFP^-^ puncta. Cell lines were generated in a p62^−/−^ background, removing any contribution from endogenous p62. (**B**) Representative confocal fluorescence micrographs of Huh7 VHH_GFP_ mitoQC or Huh7 VHH_GFP_-p62 mitoQC cells in the absence or presence of dox. DNA (blue), mCherry (red), and GFP (cyan) are shown. Scale bars are 20 µm. (**C**) Number of mCh^+^/GFP^−^ puncta per cell. Results are expressed as the mean ± SEM from three independent experiments (N=3). Significant differences are indicated (****, *P*<0.0001; one-way ANOVA with Tukey’s multiple-comparisons test); differences that were not significant are not shown. (**D**) Immunoblot analysis of β-actin, p62, VHH, GFP, and the mitochondrial proteins VDAC1 and COX4 in Huh7 VHH_GFP_ mitoQC or Huh7 VHH_GFP_-p62 mitoQC cells in the absence or presence of dox. The p62 antibody detects VHH_GFP_-p62; the VHH antibody detects VHH_GFP_-p62 (high) and VHH_GFP_ (low); and the GFP antibody detects mCherry-GFP-FIS1.

### Recruitment of VHH_GFP_-p62 to the PVM of *P. berghei* UIS4-GFP

To test whether p62 recruitment to the PVM could promote autophagic targeting of liver-stage parasites, Huh7 cells expressing VHH_GFP_-p62 were infected with *P. berghei* UIS4-GFP salivary gland sporozoites (Fig. 5). Importantly, supplementation of cell culture medium with 62.5 ng/mL of dox, sufficient to induce expression of VHH_GFP_ or VHH_GFP_-p62 (Fig. 4D), did not measurably affect liver-stage development (Fig. 5, Fig. S5, and Fig. S6). Expression of VHH_GFP_-p62 increased p62 recruitment to the PVM of both wild-type *P. berghei* (Fig. S6A-B) and UIS4-GFP liver stages (Fig. 5A-B), with substantially greater recruitment observed for UIS4-GFP (Fig. S7). Expression of either VHH_GFP_ or VHH_GFP_-p62 did not significantly affect infection rate or liver-stage development of either wild-type (Fig. S6C-D) or UIS4-GFP (Fig. 5C-D) parasites. Together, these results show that VHH_GFP_-p62 can be selectively enriched at the PVM of GFP-tagged *Plasmodium* liver stages, confirming that the nanobody-based system can be used to induce recruitment of host proteins to the parasite PVM. However, although VHH_GFP_-p62 efficiently directed GFP-tagged mitochondria into the autophagic pathway, its recruitment to the PVM did not impair *P. berghei* liver-stage development.

**Figure 5.**
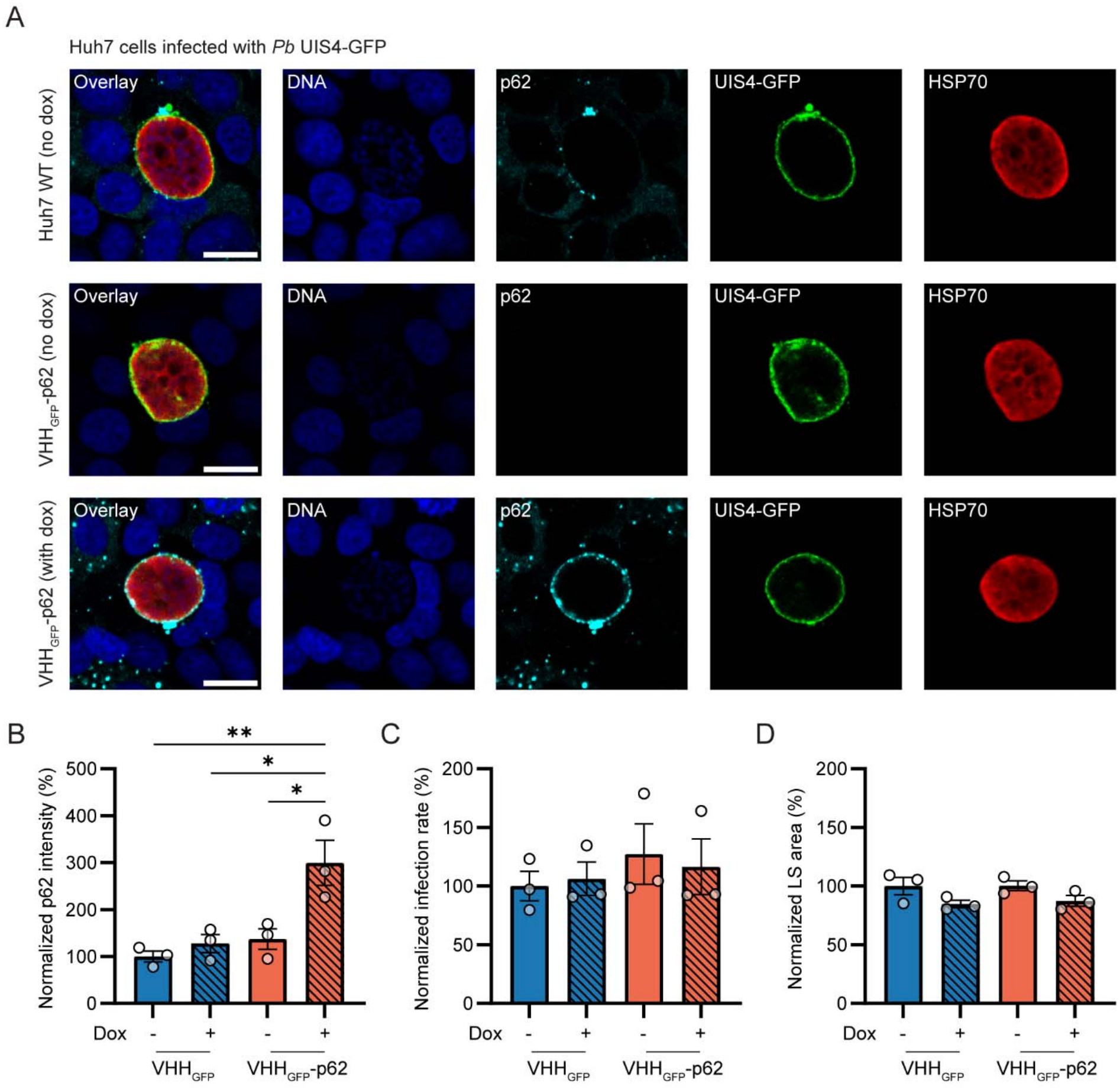
Recruitment of VHH_GFP_-p62 to the PVM of *P. berghei* (*Pb*) UIS4-GFP liver stages. VHH_GFP_ and VHH_GFP_-p62 were expressed in Huh7 p62^−/−^ cells under the control of a dox-inducible promoter. (**A**) Representative confocal micrographs of Huh7 wild-type (WT) and Huh7 VHH_GFP_-p62 cells infected for 2 days with *P. berghei* UIS4-GFP in the absence or presence of dox. Cells were stained for DNA (blue), p62 (cyan), and *Pb* HSP70 (red). GFP fluorescence corresponding to UIS4-GFP is shown in green. Scale bars are 15 µm. (**B**) Normalized p62 fluorescence intensity associated with *P. berghei* UIS4-GFP liver stages in Huh7 VHH_GFP_ and Huh7 VHH_GFP_-p62 cells in the absence or presence of dox. Median integrated fluorescence intensities were calculated for each well, averaged across 2-4 technical replicates, and normalized to infected Huh7 WT cells for each independent experiment. (**C**) Normalized infection rates of *P. berghei* UIS4-GFP in Huh7 VHH_GFP_ and Huh7 VHH_GFP_-p62 cells in the absence or presence of dox. Median infection rates were calculated from technical quadruplicates and normalized to infected Huh7 WT cells for each independent experiment. (**D**) Normalized liver-stage (LS) area of *P. berghei* UIS4-GFP in Huh7 VHH_GFP_ and Huh7 VHH_GFP_-p62 cells in the absence or presence of dox. Median areas were determined for each well, averaged across technical quadruplicates, and normalized to infected Huh7 WT cells for each independent experiment. (**B-D**) Results are expressed as mean ± SEM percents of uninduced infected VHH_GFP_ cells from three independent experiments (N=3). Statistically significant differences are indicated (*, *P*<0.05; **, *P*<0.01; one-way ANOVA with Tukey’s multiple-comparisons test); differences that were not significant are not shown.

## DISCUSSION

In this study, we developed a nanobody-based system to induce proximity between host proteins and the PVM of intracellular *Plasmodium* liver stages (Fig. 1). Using transgenic *P. berghei* parasites expressing GFP fused to the host cytosol-exposed domain of the PVM protein UIS4, we demonstrated recruitment of anti-GFP nanobodies (VHH_GFP_) and associated fusion proteins to the parasite-host interface (Fig. 2, 3, and 5). We further showed that the VHH_GFP_-p62 fusion protein retains the ability to direct GFP-tagged mitochondrial cargo into the autophagic pathway, resulting in degradation of associated mitochondrial components (Fig. 4). However, despite efficient recruitment of VHH_GFP_-p62 to *P. berghei* parasites, this strategy did not measurably affect liver-stage development (Fig. 5). Therefore, although this study did not identify a validated effector for therapeutic development, it establishes a proximity-inducing platform to manipulate and investigate host-parasite interactions during the liver phase of *Plasmodium* infection.

One of the limitations of our nanobody-based system is that GFP-tagging of UIS4 leads to delayed infection kinetics (Fig. 2F), a phenotype that was similarly observed in *Plasmodium* parasites expressing UIS4-HaloTag (15). This limitation could potentially be addressed by optimizing the linker sequence between UIS4 and GFP (20) or by generating parasites carrying both wild-type UIS4 and UIS4-GFP alleles. In addition, the identification of VHHs directly targeting UIS4, or other PVM proteins, could eliminate the need for transgenic parasites altogether and enable application to additional *Plasmodium* species, including those responsible for relapsing malaria. Despite these limitations, the nanobody-based system presented here constitutes a useful platform to dissect host cell-autonomous defense mechanisms during *Plasmodium* liver-stage development.

The interaction of intracellular pathogens with host autophagy is complex, involving both pathogen-supportive and pathogen-restrictive mechanisms (21–23), particularly during liver-stage infection (24, 25). Indeed, in addition to its role in antimicrobial autophagy, p62 has been reported to promote *P. berghei* survival through activation of the KEAP1-NRF2 pathway (26). In the present study, however, forced recruitment of p62 to the PVM was intended to engage the autophagic degradation machinery. Although this approach increased p62 enrichment at the PVM, it was insufficient to impair *P. berghei* liver-stage development (Fig. 5, S6, and S7). Despite this lack of effect on *P. berghei*, forced p62 recruitment may still prove effective against liver stages of human *Plasmodium* species. Compared with the rapid liver-stage development of *P. berghei*, *P. falciparum* and *P. vivax* liver stages indeed develop over longer periods (11, 27), potentially providing host autophagy with additional time to act on intracellular parasites. This consideration may be particularly relevant for hypnozoites, which remain small and metabolically quiescent for an extended time and therefore represent a substantially smaller target than actively replicating liver-stage schizonts. More broadly, pathogens often suppress host autophagy to support intracellular survival (21–23, 28), which may limit the efficacy of autophagy-mediated targeted degradation strategies, unless such blocks are bypassed. For instance, *Plasmodium* UIS3 interference with ATG8-family proteins (29, 30) may represent a key barrier to p62-dependent targeted degradation, highlighting the need to design strategies that circumvent this host-pathogen interaction node in the future.

The approach presented here constitutes a platform to systematically identify and evaluate host effectors capable of altering the development of intracellular microbes, providing a foundation for the discovery of host-directed therapeutics against *Plasmodium* liver stages and other pathogens. This platform could be used to interrogate subsets of proteins involved in host autophagy (5) or to perform proteome-wide screening (31), potentially identifying effectors involved in autophagy, proteasomal degradation, host cell-autonomous defense mechanisms, and other processes that influence the recognition and clearance of intracellular microbes. Targeting pathways involved in the lysis of intracellular microbes and inflammasome activation (32, 33) might be especially interesting to explore in the future. Beyond the identification of therapeutic targets, proximity-inducing approaches complement the toolbox utilized in host cell biology and, by enabling selective manipulation of specific pathways, will contribute to the advancement of our basic understanding of host-pathogen interactions.

Host effectors identified using this platform could inform future drug discovery campaigns focused on the development of heterobifunctional molecules, molecular glues, or biologics targeting *Plasmodium* liver stages. Although proximity-inducing therapeutics may ultimately be applicable to a broad range of infectious diseases, they may be particularly valuable for infections that are poorly addressed by conventional antimicrobial strategies. Intracellular dormant microbes, including hypnozoite liver stages, should be considered primary targets for the development of proximity-inducing therapeutics, which could leverage active host pathways against these pathogens that persist in a metabolically quiescent state.

## MATERIALS AND METHODS

### Cell culture

The human hepatoma Huh7 cell line (Japanese Collection of Research Bioresources (JCRB) Cell Bank) was maintained in high-glucose Dulbecco’s Modified Eagle Medium (DMEM; Gibco) supplemented with 10% heat-inactivated fetal bovine serum (FBS; Corning), 100 U/mL of penicillin-streptomycin (Gibco), and 1% GlutaMAX^™^ (Gibco) (hereafter referred to as cell culture media) at 37°C and 5% CO_2_, unless otherwise stated.

### Cell line generation

DNA plasmids derived from pcDNA3.1(+) and encoding *P*_UBC_-mCherry-Myc (VB200310-1685nuh) and *P*_UBC_-VHH_GFP_-mCherry-Myc (VB200310-1538nbg) were obtained from VectorBuilder and transfected in Huh7 cells with the Lipofectamine^TM^ 3000 Reagent kit (Thermo Fisher Scientific) according to manufacturer’s instructions. Two days later, transfected cells were selected in cell culture media containing 350 μg/mL G418 (Thermo Fisher Scientific) for 3 weeks and subsequently maintained in culture medium containing 250 μg/mL G418 for an additional week. Prior to experimentation and cryopreservation, cells were cultured in G418-free medium.

VHH_GFP_ (5, 17) and VHH_GFP_-p62 expression constructs were generated in-house based on a previously described ePiggyBac transposable element plasmid backbone (34) containing a Tet-on (*P*_TRE-tight_) promoter and a neomycin (G418) resistance cassette. Previously described Huh7 p62^−/−^ cells (5) were co-electroporated with plasmids encoding VHH_GFP_ or VHH_GFP_-p62 together with the transposase using the Neon Electroporation system (Thermo Fisher Scientific) according to the manufacturer’s instructions. Transfected cells were selected with 500 μg/mL G418, and single-cell clones were isolated by limiting dilution and expanded. The final Huh7 VHH_GFP_-p62 clone was selected based on expression level and functionality, defined by the autophagic turnover of VHH_GFP_-p62 assessed by pharmacological inhibition studies and western blot analyses. To generate mitoQC cell lines, Huh7 VHH_GFP_ and Huh7 VHH_GFP_-p62 cells were transduced with lentivirus encoding mCherry-GFP-FIS1 (VectorBuilder, VB170815-1133qek) and selected with 2 μg/mL puromycin (Gibco). Prior to experimentation and cryopreservation, cells were cultured in medium lacking G418 and puromycin.

### Generation and characterization of *P. berghei* UIS4-GFP

Transgenic *P. berghei* parasites expressing UIS4-GFP were generated using a gene replacement strategy, as previously described with modifications (15). Briefly, a DNA fragment comprising a codon-optimized UIS4-GFP fusion, the *P. berghei* DHFR/TS 3’ untranslated region, and UIS4-flanking sequences was obtained by DNA synthesis (Invitrogen) (see insert sequence, Supplementary Material S1). This DNA fragment was subcloned into plasmid pL0005 (MRA-774, BEI Resources; contributed by Andrew P. Waters) using PCR (see primer sequences, Table S1) and In-Fusion cloning (Takara Bio USA). Positive clones were identified by PCR screening, and the integrity of the insert was confirmed by DNA sequencing. The linearized UIS4-GFP construct was introduced into *P. berghei* ANKA Cl15cy1 parasites (MRA-871, BEI Resources; contributed by Chris J. Janse and Andrew P. Waters) using standard methods (35). Transgenic parasites were selected and passaged three times in Swiss Webster mice under pyrimethamine (PYR). Mice were then injected with 40 parasites from the third passage and maintained under PYR to further enrich for UIS4-GFP parasites. Once parasitemia exceeded 1%, infected blood was collected for generation of blood stocks and isolation of *P. berghei* genomic DNA. Correct integration of UIS4-GFP construct and the absence of contaminating wild-type parasites were confirmed by PCR analysis (Fig. S1 and Table S1).

### Infection of Huh7 cells with *P. berghei*

Infection of Huh7 cells with *P. berghei* sporozoites was performed as previously described (15, 36). Briefly, Huh7 cells were seeded at a density of 8 × 10^3^ cells per well in 384-well black Cellcoat µClear plates (Greiner) for imaging experiments or 384-well white solid-bottom plates (Greiner) for the dual-luciferase liver-stage assay, one day prior to infection. *Anopheles stephensi* mosquitoes infected with *P. berghei* wild-type, *P. berghei* UIS4-GFP, or the luciferase-expressing *P. berghei* ANKA strain GFP-Luc_ama1-eef1a_ (37) were produced by the SporoCore (University of Georgia, UGA), and sporozoites were isolated by salivary gland dissection. Sporozoites were suspended in Roswell Park Memorial Institute 1640 medium (RPMI; Gibco) supplemented with 20% heat-inactivated FBS. Huh7 cells were centrifuged with 5 × 10^3^ sporozoites per well for imaging experiments or 2 × 10^3^ sporozoites per well for the dual-luciferase liver-stage assay at 330 × g for 3 min using low acceleration and brake settings. Cells were incubated with sporozoites for 2 h, after which medium was replaced with culture medium. Infected cells were incubated for an additional 2 days prior to imaging or analysis using the dual-reporter liver stage assay. When indicated, culture media was supplemented with 62.5 ng/mL of doxycycline during cell seeding and again at the medium change performed 2 h post-infection.

### *P. berghei* mouse infection model

Mouse infections with *P. berghei* wild-type or UIS4-GFP salivary glands sporozoites were performed in parallel with a previous published study (15). Briefly, female C57BL/6 mice were inoculated retro-orbitally under isoflurane anesthesia with 2.5 × 10^4^ salivary gland sporozoites. Blood samples were collected from the tail vein beginning at 72 h post-infection and analyzed using thin blood smears in an unblinded manner. Smears were fixed in 100% methanol for 30s, air-dried, and stained with 10% Giemsa solution for 15 min. Following gentle washing with distilled water and drying, slides were examined using a Nikon Eclipse E200 microscope equipped with a 100× oil-immersion. Parasitemia was determined as the percentage of infected erythrocytes across 15-20 fields of view, each typically containing 100-200 erythrocytes. Parasite genomic DNA was extracted from the blood of sporozoite-infected mice and used to confirm the genotype of transgenic parasites.

### Microscopy-based *P. berghei* liver-stage assay

Immunostaining, image acquisition, and image analysis of *P. berghei*-infected Huh7 cells were performed as previously described with modifications (15). At the end of infection experiments, cells were fixed in D-PBS containing 4% paraformaldehyde (Electron Microscopy Sciences) for 15 min at room temperature (RT), washed three times with D-PBS, and incubated for 30 min at RT in D-PBS containing 0.2% Triton X-100 (Sigma-Aldrich) and 2% bovine serum albumin (Sigma-Aldrich) (hereafter referred to as permeabilization/blocking (PB) buffer). Samples were then incubated for 3 h in PB buffer containind primary antibodies (αUIS4*_Pb_* goat IgG (SICGEN; 1:250), αHSP70*_Pc_* rabbit IgG ((38); 1:5,000), αp62 (Fitzgerald, 20R-PP001; 1:200)), washed three times with D-PBS, and incubated for 1 h at RT in PB buffer containing Alexa Fluor-conjugated secondary antibodies (Invitrogen; 1:1,000) and 2 µg/mL Hoechst 33342 (Thermo Fisher Scientific). Samples were then washed three times with D-PBS and stored at 4°C, protected from light, until imaging.

Images covering the entire area of each well were acquired using a 20× air objective on an ImageXpress Micro Confocal microscope (IXMC; Molecular Devices) and analyzed using a CellProfiler (v4.2.4) pipeline, as previously described (15). Liver stages were identified by detecting objects within a defined size range that were positive for the parasite cytosolic marker HSP70 and/or the parasitophorous vacuolar membrane marker UIS4 (or UIS4-GFP). Host cell numbers were determined by counting Hoechst-positive objects within a defined size range. Representative pictures were acquired using either a 20× or 40× objectives on a Zeiss LSM980 laser-scanning microscope equipped with Airyscan 2 and processed using FIJI (v1.53t).

### Dual-reporter *P. berghei* liver-stage assay

The Dual-Glo luciferase assay (Promega) was used to quantify the relative number of Renilla luciferase-expressing Huh7 cells (Huh7_Rluc_) and the development of firefly luciferase-expressing *P. berghei* (*Pb*_Fluc_) liver stages, as previously described (36). Briefly, culture medium was replaced with 20 µL of Dual-Glo luciferase reagent per well. Plates were incubated for 10 min at RT in the dark and shaken prior to measurement of the firefly luciferase signal. Stop & Glo reagent was then diluted 1:1 in phenol red-free DMEM (Gibco), and 40 µL was added per well. Plates were incubated for 20 min at RT in the dark and shaken prior to measurement of the Renilla luciferase signal. Luminescence was measured using either a CLARIOstar or PHERAstar FSX plate reader (BMG Labtech). For dose-response experiments, firefly and renilla luciferase signals were normalized to DMSO-treated controls. For parasite development, DMSO-treated infected wells and DMSO-treated uninfected wells were defined as 100% and 0%, respectively. For host-cell viability, DMSO-treated wells containing Huh7_Renilla_ and wells lacking host cells were defined as 100% and 0%, respectively. Dose-response curves were fitted using GraphPad Prism (v9.5).

### Detection of mCh^+^/GFP^−^ puncta by fluorescence microscopy

The detection of mCh^+^/GFP^−^ puncta by fluorescence microscopy was performed as previously described with modifications (5). Briefly, Huh7 VHH_GFP_ mitoQC and Huh7 VHH_GFP_-p62 mitoQC cells were seeded in 96-well plates (Greiner) at a density of 1.2 × 10^4^ cells per well. After 15 h, cells were treated with 62.5 ng/mL doxycycline for 72 h. Cells were then stained with 2 μg/ml Hoechst 33342 trihydrochloride trihydrate (Invitrogen) for 1 h, the medium was replaced, and imaging was performed using a Yokogawa CV7000 confocal microscope at 37 °C and 5% CO_2_. To assess the effect of autophagy inhibitors on mCh^+^/GFP^−-^ puncta formation, 100 nM bafilomycin A1 (Merck, 19-148) or 5 µM PIK-III (Novartis) was added 15 h or 72 h prior to imaging, respectively. Images were processed using ImageJ (v1.53t), analyzed using a custom CellProfiler (v4.2.4) pipeline, and further processed using KNIME (v4.6.5), as previously described (5).

### Immunoblotting

Huh7 VHH_GFP_ mitoQC and Huh7 VHH_GFP_-p62 mitoQC cells were seeded in 24-well plates (Greiner) at a density of 4 × 10^4^ cells per well and incubated for 15 h prior to treatment with 62.5 ng/mL doxycycline for 72 h. Immunoblotting was then performed as previously described (5). Briefly, cells were washed with cold PBS, lysed in cold RIPA buffer (Thermo Scientific, 89901) supplemented with cOmplete ULTRA EDTA-free protease inhibitor cocktail (Roche, 5892791001), and sonicated using a tip-sonicator (15 pulses, 40% intensity). Protein concentrations were determined using a BCA Protein Assay (Thermo Scientific, 23228). Whole-cell lysates were mixed with NuPAGE LDS Sample Buffer (Invitrogen, NP0007) supplemented with NuPAGE Sample Reducing Agent (Invitrogen, NP0009), loaded onto pre-cast NuPAGE 4-12% Bis-Tris gels (Invitrogen, WG1403BOX), and separated by electrophoresis at 120 V for 2 h using NuPAGE MES SDS Running Buffer (Invitrogen, NP0002). Proteins were transferred to 0.2 µm PVDF membranes (Bio-Rad, 1704157) using a Trans-Blot Turbo Transfer System (Bio-Rad, 1704150EDU) for 7 min. Membranes were blocked for 30 min at 25 °C using Intercept Blocking Buffer (LI-COR Biotech, 927-70001). Membranes were incubated with primary antibodies against β-actin (Cell Signaling Technology, 3700S; 1:5,000), p62 (BD Biosciences, 610833; 1:500), VHH (Rockland, 200-401-GM6; 1:500), GFP (Cell Signaling Technology, 2956S; 1:500), VDAC1 (Cell Signaling Technology, 4866S; 1:500), COX4 (Cell Signaling Technology, 4850S; 1:500), and/or TOMM20 (Abcam, ab283317, 1:500) in Intercept Blocking Buffer supplemented with 0.1% Tween 20. Membranes were washed three times with PBS containing 0.1% Tween 20 and incubated for 2 h at 25 °C with IRDye® 800CW Donkey anti-Rabbit IgG (LI-COR Biotech, 926-32213; 1:5,000) and IRDye® 680RD Donkey anti-Mouse IgG (LI-COR Biotech, 926-68072; 1:5,000). Membranes were washed three times with PBS containing 0.1% Tween 20 and imaged using an Odyssey Infrared Imaging System (LI-COR).

### Preparation of graphs, statistical analysis, and artwork

Statistical tests, numbers of technical replicates, and number of independent experiments (N) are specified in the corresponding figure legends. FIJI (v1.53t), BioRender (biorender.com), GraphPad Prism, Adobe Illustrator (v28.3), and SnapGene (Dotmatics; snapgene.com) were used for figure preparation and data visualization. Selected microscopy images were pseudocolored for presentation purposes.

### Ethical statement for animal use

Female C57BL/6 (Jackson Laboratory) and Swiss Webster (Charles River Laboratories) mice aged 6–8 weeks were maintained in an Association for Assessment and Accreditation of Laboratory Animal Care (AAALAC)-accredited facility at Novartis AG. All experiments were conducted in accordance with protocols approved by the Institutional Animal Care and Use Committee (IACUC, Novartis). Mice were anesthetized with isoflurane (3% isoflurane in oxygen at 2 L/min) prior to retro-orbital injections and euthanized with CO_2_ inhalation followed by either cervical dislocation or bilateral thoracotomy for terminal blood collection. Euthanasia procedures were performed in accordance with the most recent American Veterinary Medical Association (AVMA) Guidelines for Euthanasia of Animals or as approved by the IACUC and attending veterinarian.

## Data availability

Requests for compounds, transgenic cell lines, and transgenic parasites are subject to Material Transfer Agreements (Novartis Biomedical Research). All data supporting the findings of this study are available from the corresponding authors upon reasonable request.

## ACKNOWLEDGEMENTS

The authors thank Thomas Krucker and Thierry T. Diagana for their support and mentorship throughout this study. The authors also thank the SporoCore group (University of Georgia) for the production of *P. berghei*-infected mosquitoes. This work was supported by the Gates Foundation (INV010720; Thierry T. Diagana). The conclusions and opinions expressed in this work are those of the authors alone and shall not be attributed to the Gates Foundation. All authors were employees and/or shareholders of Novartis Pharma AG during the course of this study.

## AUTHOR CONTRIBUTIONS

**Laura Torres**: Conceptualization, Data curation, Formal analysis, Investigation, Methodology, Visualization, Writing - original draft. **Zacharias Thiel**: Conceptualization, Data curation, Formal analysis, Investigation, Methodology. **Ashley A. Lantigua**: Conceptualization, Investigation. **Carole Manneville**: Investigation, Methodology. **Matthew E. Fishbaugher**: Investigation, Methodology. **Melanie Lam**: Investigation. **Jyothsna R. Kumar**: Investigation. **Allison Torres**: Investigation. **Maude Patoor**: Conceptualization. **David Marcellin**: Conceptualization, Investigation. **Sebastian A. Mikolajczak**: Conceptualization, Supervision. **Beat Nyfeler**: Conceptualization, Supervision. **Anke Harupa**: Conceptualization, Investigation, Methodology, Supervision, Writing - original draft. **Gabriel Mitchell**: Conceptualization, Formal analysis, Investigation, Methodology, Project administration, Supervision, Visualization, Writing - original draft. **All authors**: Writing - review & editing.

## ADDITIONAL FILES

**Supplementary Material S1.** DNA sequence of the UIS4-GFP insert.

**Figure S1.**
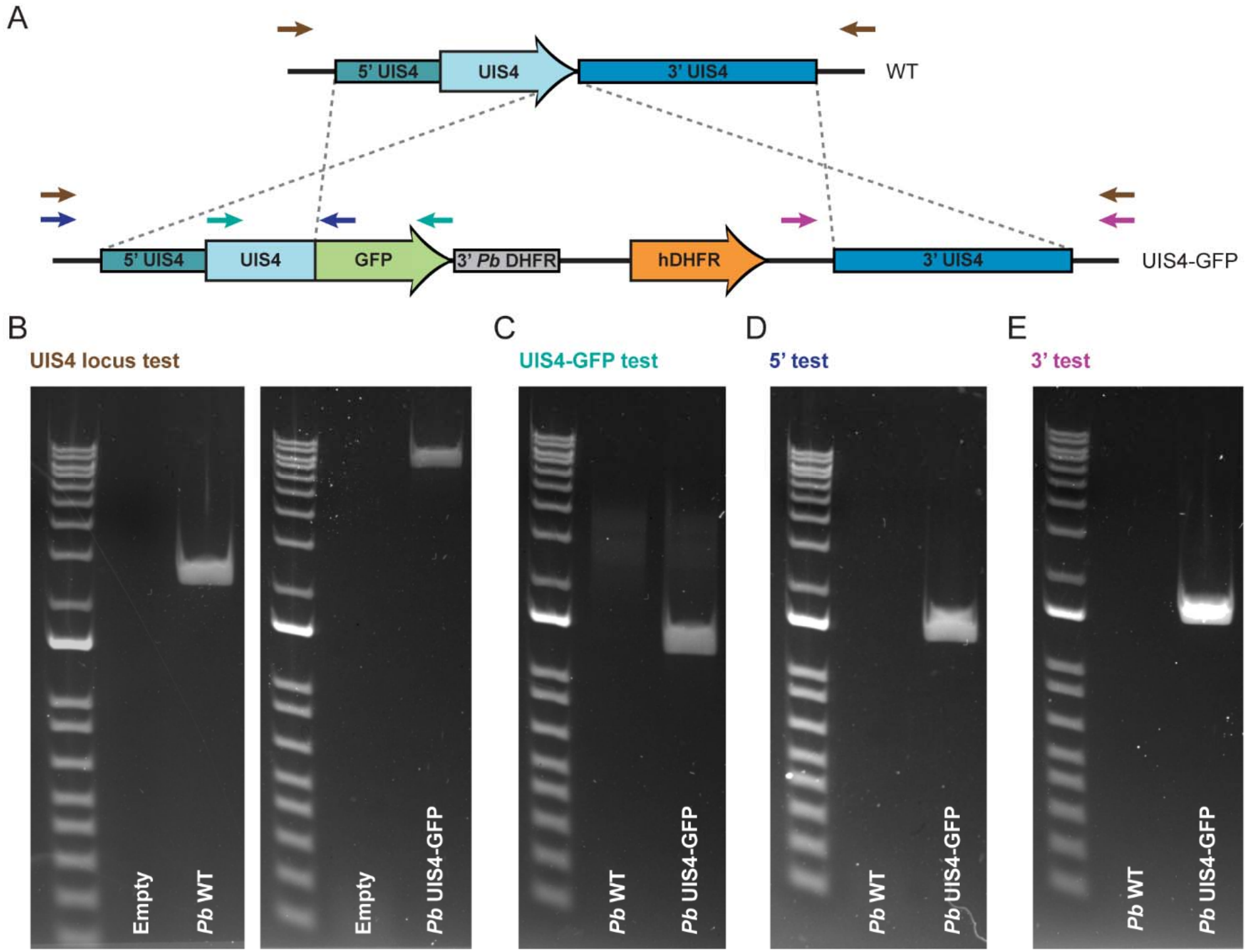
Genotyping of *P. berghei* (*Pb*) UIS4-GFP parasites. (**A**) Schematic of the UIS4 locus in *P. berghei* wild-type (WT) and *P. berghei* UIS4-GFP parasites. Dotted grey lines indicate the homologous region used for allelic replacement. Brown arrows indicate primers that amplify the WT UIS4 and UIS4-GFP loci, producing shorter and longer fragments, respectively. Turquoise arrows indicate primers that amplify a UIS4-GFP-specific fragment, whereas blue and purple arrows indicate primers that amplify the 5’ and 3’ integration junctions, respectively. (**B**) PCR analysis of the UIS4 locus in *P. berghei* WT and UIS4-GFP parasites. (**C**) UIS4-GFP-specific PCR analysis. (**D, E**) PCR analysis of the 5′ and 3′ integration junctions, respectively. Representative agarose gels are shown. The E-Gel™ 1 Kb Plus DNA Ladder (Invitrogen) is included. The *P. berghei* WT gel shown in (B) was previously published (15), as the UIS4-HaloTag and UIS4-GFP parasite lines were genotyped in parallel. *Pb* DHFR, *P. berghei* dihydrofolate reductase; hDHFR, human dihydrofolate reductase.

**Figure S2.**
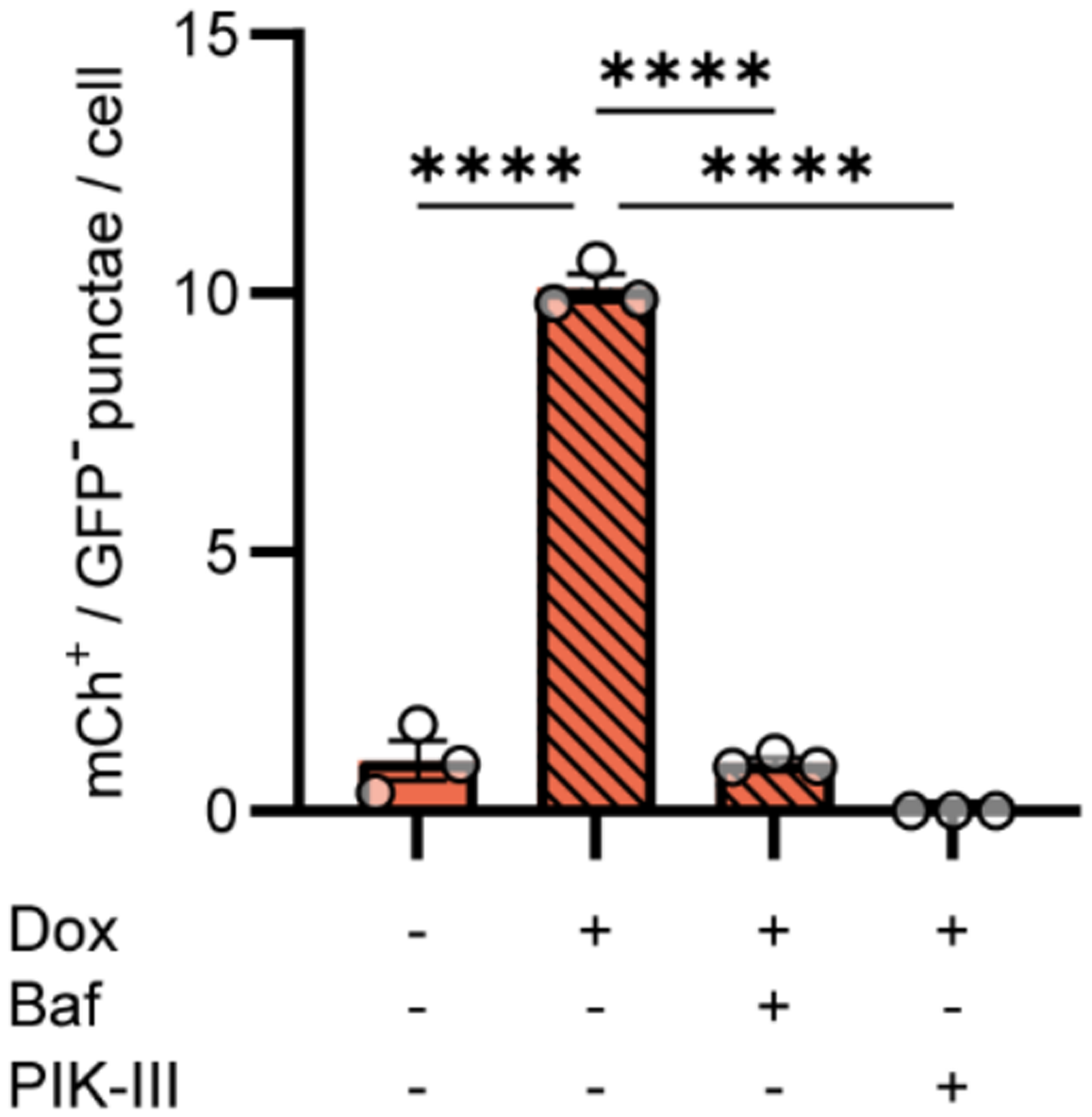
Number of mCh^+^/GFP^−^ puncta in Huh7 VHH_GFP_-p62 mitoQC cells in the absence or presence of doxycycline (dox) and following treatment with bafilomycin A1 (Baf; 100 nM for 15 h) or PIK-III (5 µM for 72 h). Results are expressed as the mean ± SEM from three independent experiments (N=3). Significant differences are indicated (****, *P*<0.0001; one-way ANOVA with Tukey’s multiple-comparisons test); differences that were not significant are not shown. Some data are shared with Fig. 4.

**Figure S3.**
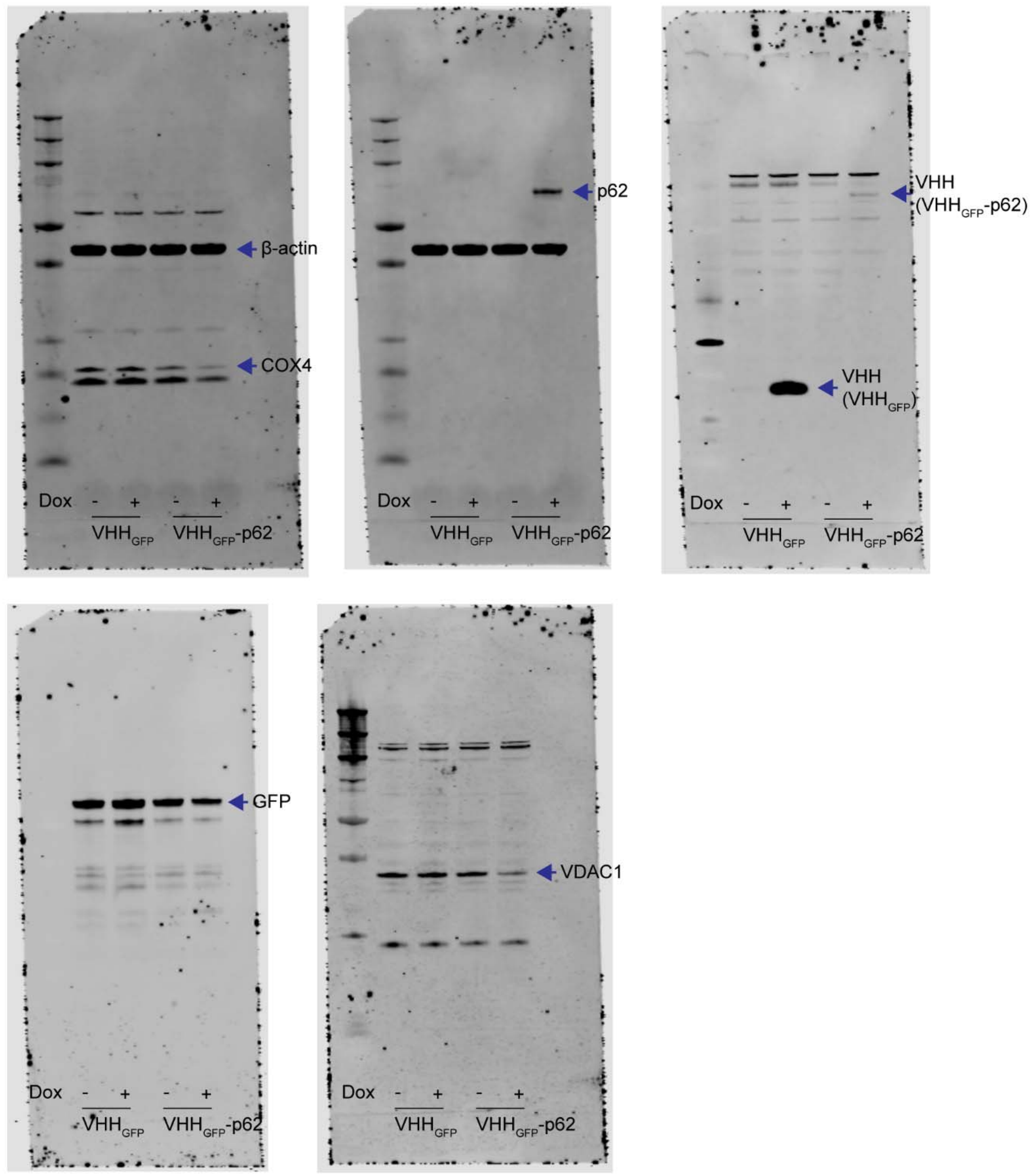
Uncropped immunoblots associated with Figure 4. Blue arrows indicate bands corresponding to β-actin, COX4, p62 (VHH_GFP_-p62), VHH_GFP_ and VHH_GFP_-p62 detected by the anti-VHH antibody, GFP (mCherry-GFP-FIS1), and VDAC1. COX4 and VDAC1 are mitochondrial proteins. Precision Plus Protein Dual Color Standards (Bio-Rad, Cat. No. 1610374) were used as molecular-weight markers. Dox, doxycycline.

**Figure S4.**
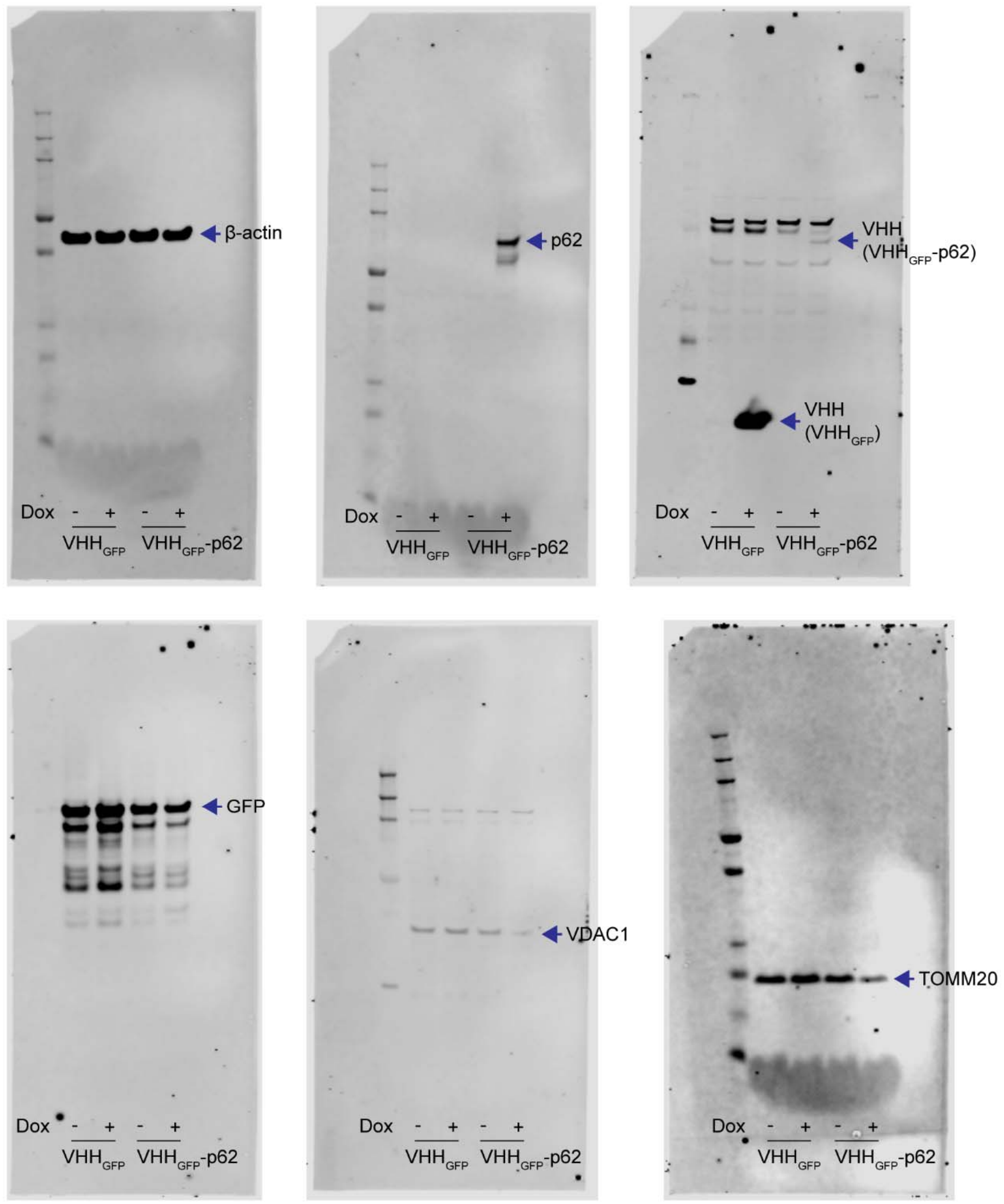
Uncropped immunoblot from a repeat experiment associated with Figure 4. Blue arrows indicate bands corresponding to β-actin, p62 (VHH_GFP_-p62), VHH_GFP_ and VHH_GFP_-p62 detected by the anti-VHH antibody, GFP (mCherry-GFP-FIS1), VDAC1, and TOMM20. VDAC1 and TOMM20 are mitochondrial proteins. Precision Plus Protein Dual Color Standards (Bio-Rad, Cat. No. 1610374) were used as molecular-weight markers. Dox, doxycycline.

**Figure S5.**
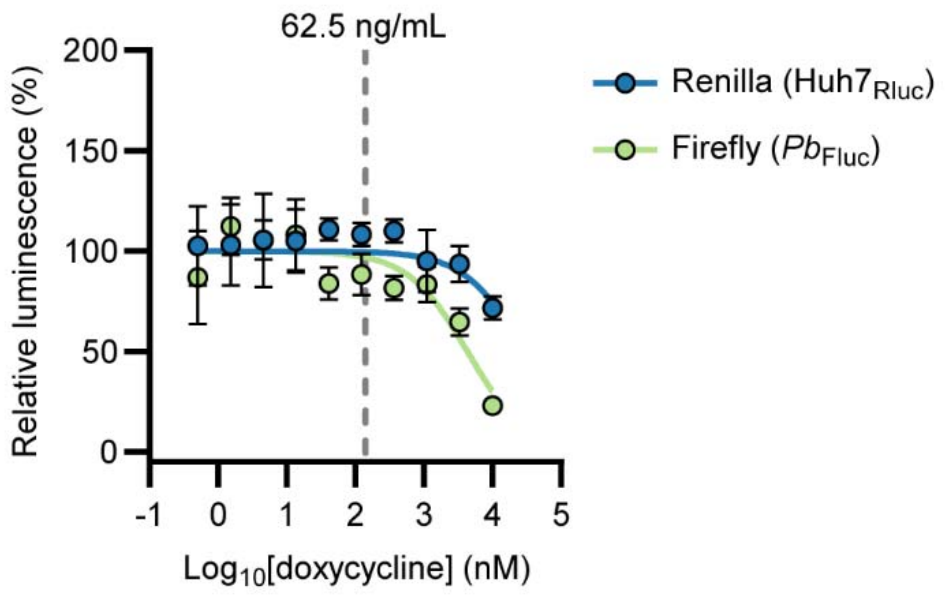
Dose-response analysis of doxycycline effects on *P. berghei* (*Pb*_Fluc_) liver-stage development and Huh7 (Huh7_Rluc_) viability, as determined using the dual-luciferase liver-stage assay at 2 days post-infection. Results are presented as the mean ± SEM from three independent experiments performed with technical duplicates. Values are normalized to DMSO-treated controls (100%). The dotted gray line indicates the doxycycline concentration used to induce expression in Huh7 VHH_GFP_ and Huh7 VHH_GFP_-p62 cells.

**Figure S6.**
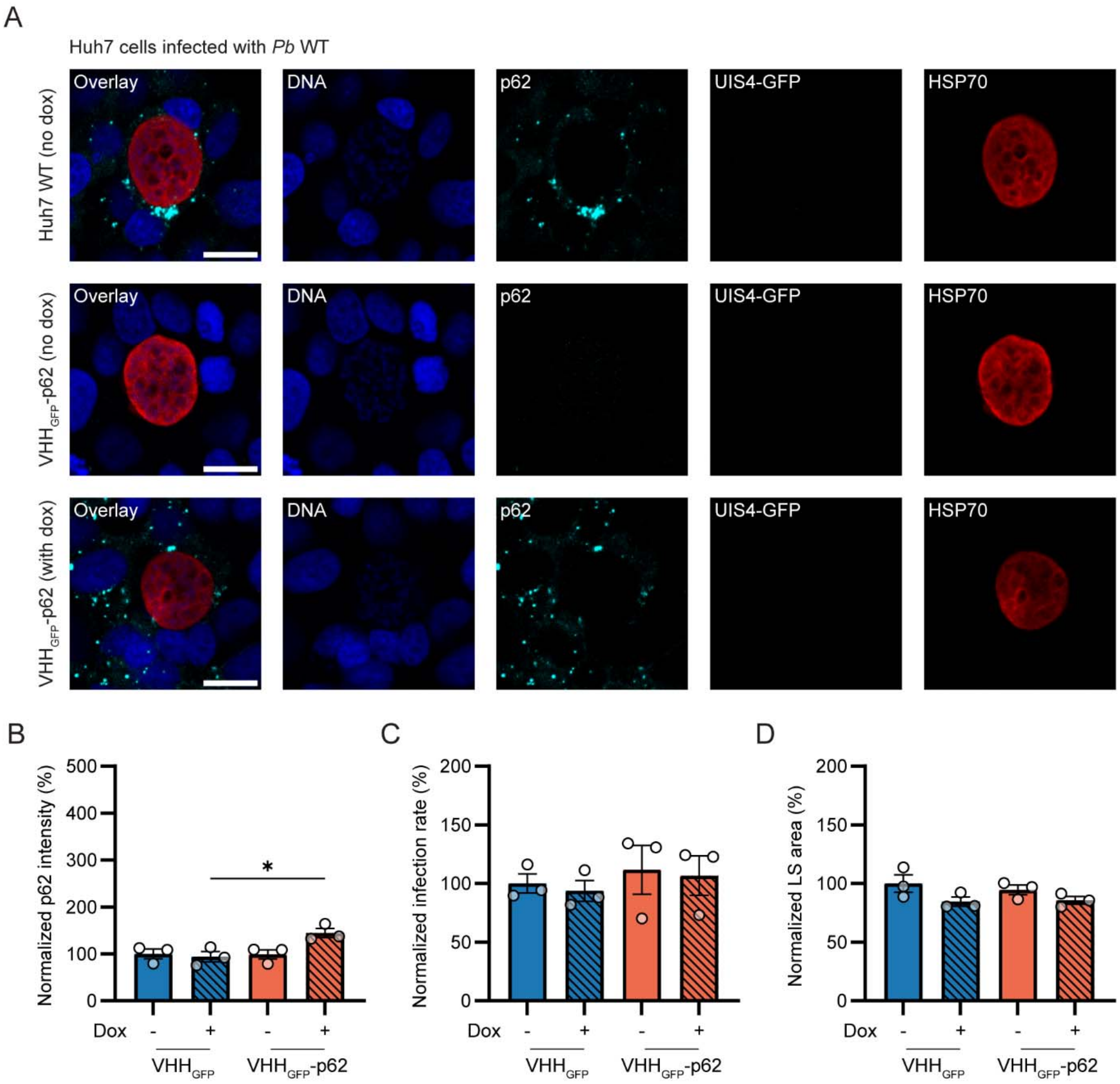
Impact of VHH_GFP_-p62 on *P. berghei* (*Pb*) WT liver stages. VHH_GFP_ and VHH_GFP_-p62 were expressed in Huh7 p62^−/−^ cells under the control of a doxycycline (dox)-inducible promoter. (**A**) Representative confocal micrographs of Huh7 WT and Huh7 VHH_GFP_-p62 cells infected for 2 days with *P. berghei* WT in the absence or presence of dox. Cells were stained for DNA (blue), p62 (cyan), and *Pb* HSP70 (red). GFP fluorescence is also shown (green). Scale bars are 15 µm. (**B**) Normalized p62 fluorescence intensity associated with *P. berghei* WT liver stages in Huh7 VHH_GFP_ and Huh7 VHH_GFP_-p62 cells in the absence or presence of dox. Median integrated fluorescence intensities were calculated for each well, averaged across 2-4 technical replicates, and normalized to infected Huh7 WT cells for each independent experiment. (**C**) Normalized infection rates of *P. berghei* WT in Huh7 VHH_GFP_ and Huh7 VHH_GFP_-p62 cells in the absence or presence of dox. Median infection rates were calculated from technical quadruplicates and normalized to infected Huh7 WT cells for each independent experiment. (**D**) Normalized liver-stage (LS) area of *P. berghei* WT in Huh7 VHH_GFP_ and Huh7 VHH_GFP_-p62 cells. Median areas were determined for each well, averaged across technical quadruplicates, and normalized to infected Huh7 WT cells for each independent experiment. (**B-D**) Results are expressed as mean ± SEM percents of uninduced infected VHH_GFP_ cells from three independent experiments (N=3). Statistically significant differences are indicated (*, *P*<0.05; one-way ANOVA with Tukey’s multiple-comparisons test); differences that were not significant are not shown.

**Figure S7.**
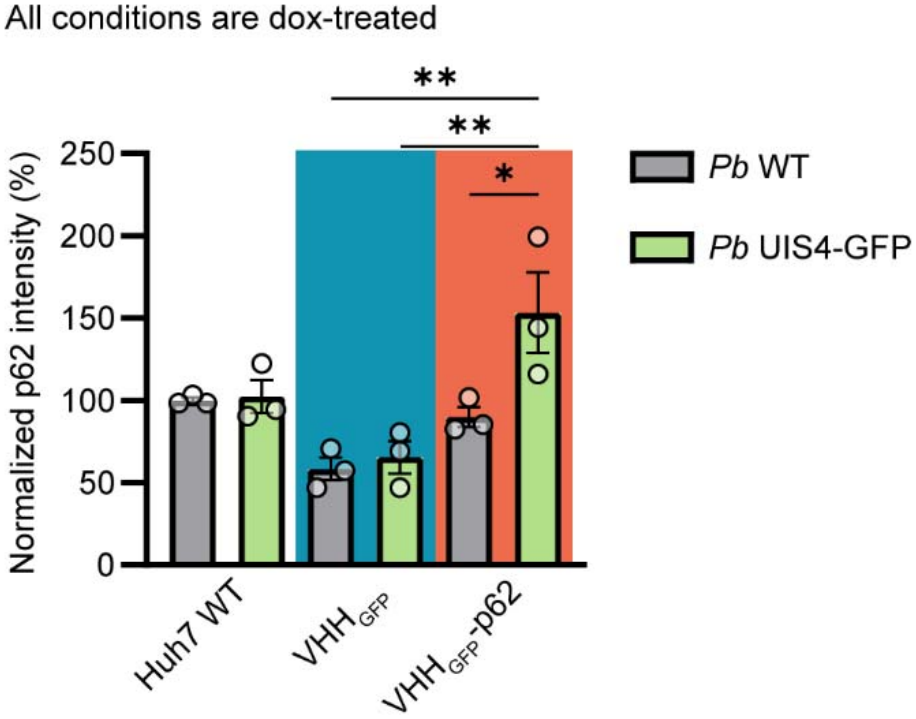
Recruitment of p62 to *P. berghei* (*Pb*) WT and *Pb* UIS4-GFP liver stages in dox-treated Huh7 WT, Huh7 VHH_GFP_, and Huh7 VHH_GFP_-p62 cells. Median integrated fluorescence intensities were calculated for each well, averaged across 2-4 technical replicates, and normalized to infected untreated (no dox) Huh7 WT cells for each parasite line and independent experiment. Results are expressed as mean ± SEM percents of dox-treated Huh7 WT cells infected with *P. berghei* WT from three independent experiments (N=3). The same data were used to generate Figure 5 and Figure S6. Statistically significant differences are indicated (*, *P*<0.05; **, *P*<0.01; one-way ANOVA with Tukey’s multiple-comparisons test); differences that were not significant are not shown.

**Table S1.**
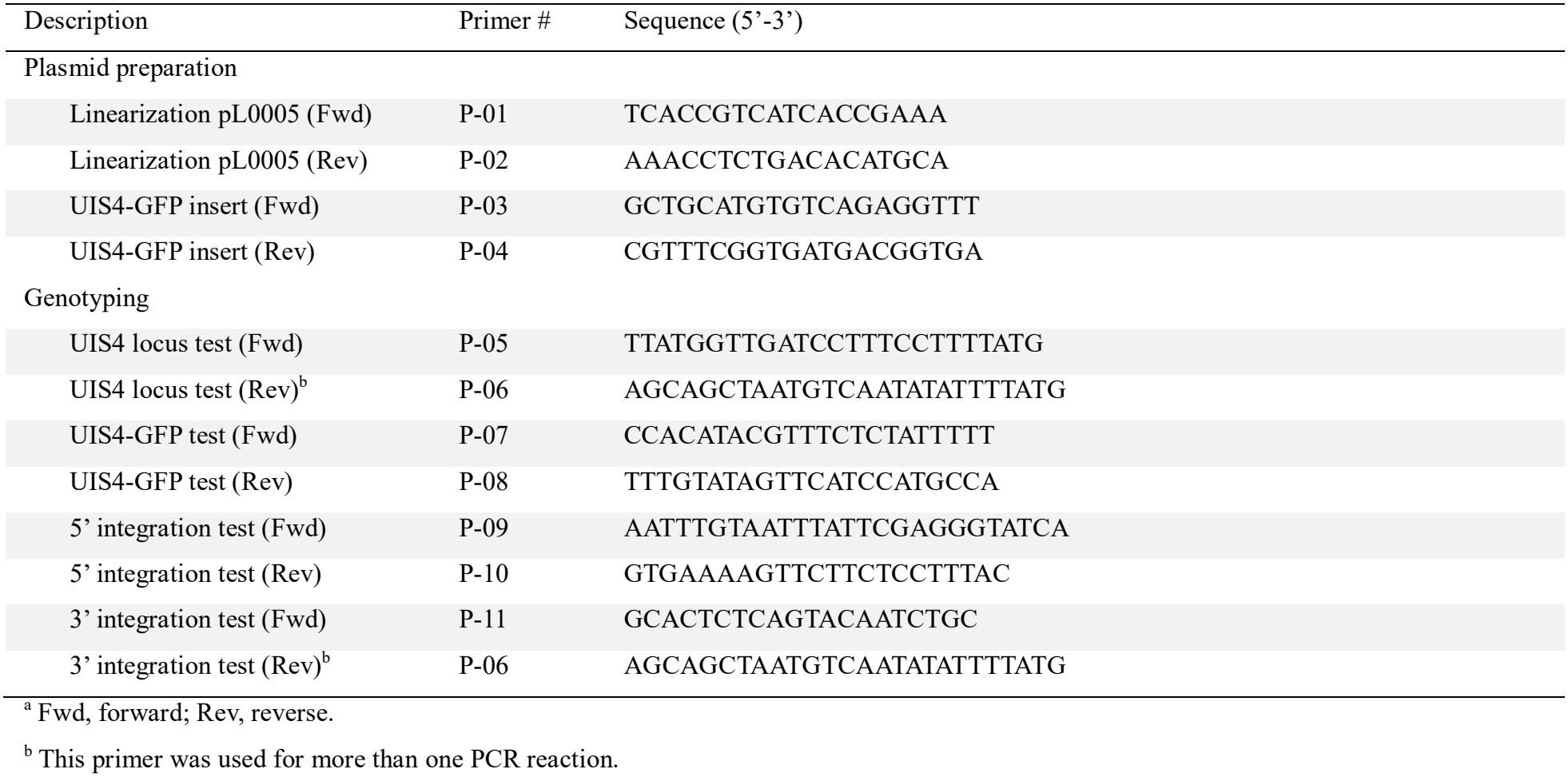
Primers used for the generation and genotyping of *P. berghei* UIS4-GFP parasites.

